# Developmental regulation of the NE-ADRA2A axis shapes sex-specific susceptibility to intestinal inflammation

**DOI:** 10.64898/2026.12.14.773883

**Authors:** Guadalupe Herrera, Zeyi Cen, Jacqueline Strikland, Santiago Cuesta

## Abstract

Inflammatory bowel disease often emerges during adolescence and early adulthood, yet pathways that shape susceptibility to intestinal inflammation across developmental stages and biological sex remain unknown. Here, we show that sympathetic stimulation selectively exacerbates chemically induced colitis in adolescent female mice by increasing norepinephrine (NE). Colonic transcriptomics in adolescent females revealed that increases in NE amplified inflammatory programs, with deconvolution indicating myeloid enrichment. Blockade of the α2A-adrenergic receptor (ADRA2A) prevented intestinal inflammation, supporting a functional role for this receptor in a downstream signaling pathway. Finally, developmental profiling in males and females revealed a transient increase in colonic *Adra2a* expression during female adolescence, with concordant age– and sex-dependent patterns in human colonic transcriptomic datasets. Together, these findings identify NE–ADRA2A signaling as a developmentally regulated neuroimmune pathway that contributes to sex– and age-dependent susceptibility to intestinal inflammation.

## INTRODUCTION

Inflammatory bowel diseases (IBDs), comprising Crohn’s disease (CD) and ulcerative colitis (UC), have emerged as a global health concern, affecting millions of individuals worldwide^1^. While the onset of disease can be observed throughout life, its incidence peaks during adolescence and early adulthood^2^. IBD pathogenesis involves complex interactions among genetic susceptibility, microbial, and environmental factors^3^. Disease course, severity, and treatment response also exhibit substantial heterogeneity, with age and biological sex being major determinants of disease outcome^4, 5^. These differences are particularly evident in early-onset IBD, which is frequently associated with more severe mucosal pathology, faster progression, and poorer long-term clinical outcomes^6, 7^. However, the biological mechanisms through which developmental stage and biological sex shape disease susceptibility and responses to environmental exposures remain poorly understood.

Although IBD affects individuals of all ages, its incidence is increasing substantially among children and adolescents^8^. Nevertheless, the triggers and mechanisms that confer susceptibility during these developmental periods remain poorly understood^9^, and pediatric-specific research and therapeutic evidence remain limited relative to those available for adult IBD^10^. Adolescence is a period of coordinated gastrointestinal remodeling across neural, neuroendocrine, and mucosal immune networks^11–15^. This developmental period also coincides with the emergence of sex-dependent differences in IBD incidence, presentation, progression, and clinical outcomes^16^. Consistent with these observations, population-based studies have identified age-dependent shifts in the male-to-female incidence ratios of CD and UC across the lifespan^17^, suggesting that biological sex and developmental stage are important determinants of intestinal inflammatory susceptibility. The mechanisms underlying these age– and sex-dependent differences, however, remain poorly defined.

Catecholaminergic signaling plays key roles in mucosal homeostasis and immune function^18–20^ and has emerged as an important neuroimmune pathway in intestinal inflammation and IBD. Among catecholamines, norepinephrine (NE) has been associated with systemic inflammation and exacerbation of intestinal inflammatory responses^21–25^. NE acts through adrenergic receptors expressed by epithelial and immune cells^26^, with effects that depend on receptor subtype and cellular context^26^. Notably, several environmental and physiological factors linked to IBD, including stress, pain, sleep disruption, hypertension, and stimulant exposure, increase sympathetic activity and alter NE signaling^27–31^, suggesting that diverse IBD-associated exposures may share the capacity to increase adrenergic tone. Whether this shared signal differentially influences mucosal responses across age and sex remains unknown.

Here, we combined pharmacological adrenergic stimulation with a murine model of dextran sulfate sodium (DSS)-induced colitis to investigate neuroimmune regulation of intestinal inflammation across developmental stages and biological sexes. We found that adrenergic stimulation selectively exacerbated colonic inflammation in adolescent females, whereas age-matched males and adult females remained largely unaffected, revealing a heightened developmentally restricted window of susceptibility in females. This phenotype was associated with increased NE levels and required signaling through the α2A-adrenoceptor (ADRA2A). Consistent with these findings, developmental profiling revealed transient, sex-dependent changes in colonic adrenergic receptor expression, with concordant age– and sex-dependent patterns observed in human colonic transcriptomic datasets. Together, these findings identify NE–ADRA2A signaling as a candidate neuroimmune mechanism underlying age– and sex-dependent susceptibility to intestinal inflammation. By defining female adolescence as a period of heightened sensitivity to adrenergic signaling, our study provides a framework for investigating developmental biomarkers of inflammatory risk and for evaluating the peripheral adrenergic axis as a potential therapeutic target.

## MATERIALS AND METHODS

### Mice

C57BL/6 mice were maintained under specific pathogen–free conditions at 22–25°C and 45–75% humidity on a 12-h reverse light/dark cycle, with standard chow available *ad libitum*. All procedures were approved by the Institutional Animal Care and Use Committees of Rutgers (PROTOCOL *#202400037*), the State University of New Jersey, and followed National Institutes of Health guidelines. At postnatal day (PND) 21, mice were weaned, separated by sex, individually housed, and randomly assigned to experimental groups.

### Experimental groups

For adolescent studies, male and female mice were assigned to four experimental groups: Water/Saline (SAL), Water/T-AMPH, DSS/SAL, and DSS/T-AMPH groups. DSS (Cat#J63606.22, MW 40 kDa, ThermoFisher Scientific, USA) was provided in drinking water at 2% from PND21 to PND23 and 1% from PND23 to PND33; control mice received water throughout the experiment. SAL or T-AMPH was administered from PND23 to PND33, feces were collected at PND28, and mice were euthanized at PND35.

For adult studies, female mice received 2% DSS from PND75 to PND77 followed by 1% DSS from PND77 to PND87, with concurrent SAL or T-AMPH from PND77 to PND87. Feces were collected at PND82, and mice were euthanized at PND89. DSS solutions were replaced every 48 hours.

### Drug administration

d-AMPH hemisulfate salt (Sigma-Aldrich, Dorset, United Kingdom) was dissolved in 0.9% saline and administered subcutaneously (s.c.) at 0.5 mg/kg of body weight (bw) twice daily for 10 consecutive days; control mice were injected with saline solution (1 mL/kg of bw). The dose and administration regimen were selected to mimic human therapeutic treatment^32, 33^.

For mechanistic experiments, adolescent female mice received the dopamine-β-hydroxylase inhibitor Etamicastat (10 mg/kg of bw; Sigma-Aldrich, Cat#SML3857)^34^ or the selective α_2A_-adrenoceptor antagonist BRL44408 maleate (5 mg/kg of bw; Tocris Bioscience, Bristol, UK)^35^, administered subcutaneously once daily throughout the T-AMPH treatment.

### Plasma neurotransmitters determinations

Blood was obtained by submandibular puncture into heparinized tubes 20 minutes after SAL or T-AMPH injection on day 5 of the treatment. Samples were centrifuged at 2000 rpm for 10 min at room temperature, and plasma was stored at −80°C. Plasma norepinephrine (NE) and dopamine (DA) levels were measured using a commercially available Mouse NE ELISA kit (AFG Bioscience, USA, Cat#EK735903) and Mouse DA ELISA kit (AFG Bioscience, USA, Cat#EK730128), according to the manufacturer’s protocol.

### Fecal Lipocalin-2 measures

Fecal samples were collected on day 5 ± 1 of the treatment and stored at −80 °C. Parallel quantification of Lipocalin-2 (Lcn-2) was performed for all experimental groups. Fecal pellets were homogenized in phosphate-buffered saline containing 0.1% Tween 20, centrifuged at 15,000 × g for 5 minutes at 4°C, and the resulting supernatants were analyzed by an ELISA kit (RayBiotech, USA, Cat#ELM-Lipocalin-2) according to the manufacturer’s instructions.

### Colon length determinations and tissue collections

At euthanasia, the colon was excised and measured from the ileocecal junction to the rectum. Colon tissues for histopathology were prepared as a Swiss-roll and fixed in 10% neutral-buffered formalin for 24 h; additional colon segments were snap-frozen and stored at −80°C for downstream RNA sequencing and quantitative PCR (qPCR) analyses.

### Histopathology and inflammation score

Paraffin-embedded distal colon sections (5 μm thick) were stained with hematoxylin and eosin and scored by an investigator blinded to experimental group allocations using established criteria. Epithelial hyperplasia, submucosal edema, goblet-cell depletion, epithelial integrity, and inflammatory-cell infiltration were each scored from 0 to 4 and summed to generate a total histopathology score ranging from 0 to 20^36^.

### RNA isolation and quantitative PCR

Total RNA was isolated from frozen colon tissues using TRIzol®. Because DSS inhibits reverse transcription and PCR reactions, RNA from DSS-exposed mice was subsequently purified using lithium chloride precipitation^37^. RNA concentration and purity were assessed spectrophotometrically, and cDNA was synthesized from an equal RNA mass for all samples.

Quantitative PCR was performed with SYBR Green chemistry on a CFX Opus 384 System. Primer sequences are provided in Table S1. Samples from all experimental groups and developmental stages were processed in parallel to minimize batch effects.

For experimental colitis groups, relative mRNA expressions were calculated using the 2^-ΔΔ*Ct*^ method and normalized to *Gapdh*. Developmental expression of adrenergic receptors (*Adra2a*, *Adrb1*, *Adrb2*) was assessed in naïve mice at PND21, PND35, and PND75. Because commonly used reference genes vary across postnatal stages^38^, an equal-input RNA strategy was used, with the same total RNA mass included in all cDNA synthesis reactions, in compliance with QIME guidelines^39, 40^. Expression was calculated relative to the female PND 21 baseline across all samples to allow for direct cross-sex comparisons; using 2^-Δ*Ct*^, where Δ*Ct* = *Ct*_sample_ – Mean *Ct*_FEMALE PND21_. Within-sample receptor abundance ratios were calculated as 2^-Δ*Ct*^, where Δ*Ct* = *Ct*_Receptor A_ – *Ct*_Receptor B_^41^.

### Bulk RNA sequencing and bioinformatic analysis

Frozen colon tissues were subjected to strand-specific, paired-end 150-bp mRNA sequencing by Azenta Life Sciences (South Plainfield, NJ, USA). Transcript-level quantification was performed using Salmon^42^ quasi-mapping against the Mus musculus reference transcriptome (GENCODE vM34, GRCm39 assembly).

### Transcriptomic statistical analysis

Data processing and statistical analyses were conducted in R. Transcript-level counts were aggregated to the gene level using tximport^43^. Differential gene expression analysis was performed using DESeq2^44^, with *p*-values adjusted for multiple testing via the Benjamini–Hochberg false discovery rate (FDR) method. Genes with an FDR < 0.05 and an absolute log2 fold change (|log2FC|) > 1 were considered differentially expressed (DEGs). For multivariate exploration, variance-stabilized counts of the 500 most variable genes were used to compute Principal Component Analysis (PCA) and PERMANOVA. Supervised dimensionality reduction was performed via sparse Partial Least Squares Discriminant Analysis (sPLS-DA)^45^. The sPLS-DA model stability and error rates were validated using 3-fold cross-validation (100 iterations) alongside permutation testing. Hierarchical clustering of the top 50 DEGs was visualized using pheatmap^46^. Gene Ontology (GO) Biological Process and Kyoto Encyclopedia of Genes and Genomes (KEGG) pathway over-representation analyses were conducted on significant DEGs utilizing the clusterProfiler^47^. A STRING-based interaction network^48^ of immune and inflammatory genes was visualized with igraph^49^ and ggraph^50^.

### Transcriptomic Deconvolution and Cellular Composition Analysis

Cell-type fractions were estimated from the bulk RNA-sequencing counts with BayesPrism algorithm^51^ using the mouse colonic single-cell RNA sequencing dataset GSE264408 as the reference atlas. Non-protein-coding, ribosomal, and mitochondrial genes were filtered out to reduce transcriptional noise and enhance prediction accuracy^52^.

To reduce compositional bias caused by DSS-associated epithelial loss^53, 54^, inferred immune fractions were normalized to the epithelial fraction and expressed per 100 epithelial cells. Myeloid-, T-cell-, and B-cell-to-epithelial ratios were compared between DSS/SAL and DSS/T-AMPH mice.

### Analysis of Publicly Available Human Datasets

Public human colonic mucosal transcriptomic datasets from healthy controls and colonic inflamed patients were retrieved from the Gene Expression Omnibus (GEO) database. Data from a youth cohort (aged 10–18 years, 31 females/47 males) and an adult cohort (aged ≥ 40 years, 24 females/11 males) were obtained from GSE126124^55^ and GSE38713^56^, respectively. Normalized log_2_-transformed expression values for *ADRA2A*, *ADRB1*, and *ADRB2* were extracted for cross-sex comparisons within each age category. Since receptor expression did not differ significantly between disease states within each sex (***Supplementary Figure 1***), data were combined for subsequent analyses. *ADRA2A*/*ADRB1* and *ADRA2A*/*ADRB2* expression levels were calculated for individual samples prior to statistical analysis.

### Statistical analysis

Statistical analyses were conducted utilizing GraphPad Prism software (version 11.0.0). Data are expressed as mean ± standard error of the mean (SEM), and a *p*-value < 0.05 was considered statistically significant. Distribution and variance assumptions were assessed before testing systematically assessed. Body-weight trajectories were analyzed using a repeated-measures two-way ANOVA. Factorial studies were analyzed using two-way ANOVA for condition and treatment, or for sex and age, as appropriate. Mechanistic experiments in which all groups received DSS were analyzed by one-way ANOVA. Significant effects were followed by Bonferroni-adjusted post hoc comparisons. Two-group comparisons used unpaired two-tailed Student *t-*tests or Mann–Whitney tests when parametric assumptions were not met. Transcriptomic analyses were performed as described above.

## RESULTS

### Stimulating sympathetic signaling during adolescence selectively exacerbates DSS-induced intestinal inflammation in female mice

Multiple environmental factors associated with intestinal inflammation increase sympathetic nervous system activity and elevate NE signaling while simultaneously engaging numerous neuroendocrine pathways^27–31^. Consequently, determining the specific contribution of NE to inflammatory responses in these contexts can be challenging. Therefore, we selected a pharmacological approach using amphetamine (AMPH). AMPH reliably elevates extracellular NE levels by blocking and reversing monoamine transporters^57^, providing a controlled and reproducible method for modulating catecholamine availability. Given the widespread therapeutic use of AMPH-based medications during childhood and adolescence^58, 59^, we selected 0.5 mg/kg, a dose that models therapeutically relevant exposure^32, 33^ (T-AMPH) to examine how enhanced adrenergic signaling influences susceptibility to intestinal inflammation. To address this question, male and female mice exposed to DSS were injected with SAL or T-AMPH twice daily for 10 days, from PND23 to PND33 (**Figure 1A**). Body weight was monitored throughout the treatment. As expected for this developmental stage, we found a progressive increase in weight across treatments in males and females during adolescence. However, DSS-exposed females receiving T-AMPH exhibited significant reduction in cumulative body weight compared with all other experimental groups (**Figure 1B**, two-way repeated-measures ANOVA: Time effect: F_(6,174)_ = 104, *p < 0.0001*; Group effect: F_(3,29)_ = 4.889, *p = 0.0072*; Time x Group interaction: F_(18,174)_ = 4.411, *p = 0.0001*; Bonferroni *post hoc p < 0.05* from day 6 to day 12). In contrast, T-AMPH exposure did not alter weight gain in adolescent males (**Figure 1F**), indicating a sex-dependent response to the catecholamine-modulating exposure. To determine whether these changes were accompanied by increased intestinal inflammation, we assessed established readouts of pathology, including fecal Lcn-2, colon length, and histopathological scoring^60^. Lcn-2, a validated biomarker of neutrophil-associated gut inflammation, was measured in stools collected after 5 days of stimulant exposure. We found a robust increase in the levels of this biomarker in DSS-treated females exposed to T-AMPH compared with DSS-SAL (**Figure 1C**; two-way ANOVA: main effect of condition F_(1,17)_ = 155, *p < 0.0001*; main effect of treatment F_(1,17)_ = 121.4, *p < 0.0001*; condition x treatment interaction F_(1,17)_ = 121.2, *p < 0.0001*; Bonferroni *post hoc*: DSS/T-AMPH vs all other groups, *p < 0.0001*). In contrast, in males, no differences were observed among SAL and T-AMPH groups, although DSS exposure significantly led to a consistent increase in the levels of Lcn-2 (**Figure 1G**; two-way ANOVA: main effect of condition F_(1,19)_ = 19.82, *p = 0.0003*; no main effect of treatment F_(1,18)_ = 1.299, *p = 0.2693*; no main effect of condition x treatment interaction F_(1,18)_ = 1.345, *p < 0.2612*; Bonferroni *post hoc*: DSS/SAL vs Water/SAL, *p < 0.0077;* DSS/SAL vs Water/T-AMPH, *p < 0.0079*), suggesting that psychostimulant exposure did not exacerbate this DSS-associated inflammatory response in adolescent males. Consistent with these changes, we also found that while DSS exposure significantly reduced colon length in both sexes, T-AMPH treatment only exacerbated this effect in females (**Figure 1D**; Two-way ANOVA ***<u>females</u>*:** main effect of condition F_(1,28)_ = 56.20, *p < 0.0001*; main effect of treatment F_(1,28)_ = 4.659, *p < 0.0396*; condition x treatment interaction F_(1,28)_ = 23.72, *p < 0.0001*; Bonferroni *post hoc*: DSS/T-AMPH vs Water/SAL and Water/T-AMPH, *p < 0.0001*; DSS/SAL vs DSS/T-AMPH, *p = 0.0002;* **Figure 1H**; ***<u>males</u>***: main effect of condition F_(1,19)_=10.96, *p=0.0037;* no main effect of treatment F_(1,19)_ = 1.299, *p = 0.8796*; no main effect of condition x treatment interaction F_(1,19)_ = 1.77, *p < 0.1992*; Bonferroni *post hoc*: Water/T-AMPH vs DSS/T-AMPH, *p<0.0207*). Finally, histopathological evaluation in colon tissues confirm that the overall inflammatory profile induced by DSS exposure is significantly higher in T-AMPH exposed females (**Figure 1E**; two-way ANOVA: main effect of condition F_(1,16)_ = 59.48, *p < 0.0001*; main effect of treatment F_(1,16)_ = 13.52, *p = 0.0020*; condition x treatment interaction F_(1,16)_ = 7.95, *p = 0.0123*; Bonferroni post hoc: DSS/T-AMPH vs DSS/SAL, *p = 0.0015*), while no significant differences were detected between DSS/SAL and DSS/T-AMPH males (**Figure 1I**). Together, these findings demonstrate a selective enhancement of susceptibility to DSS-induced intestinal inflammation in adolescent female mice, revealing a sex-dependent response to catecholaminergic modulating factors.

**Figure 1.**
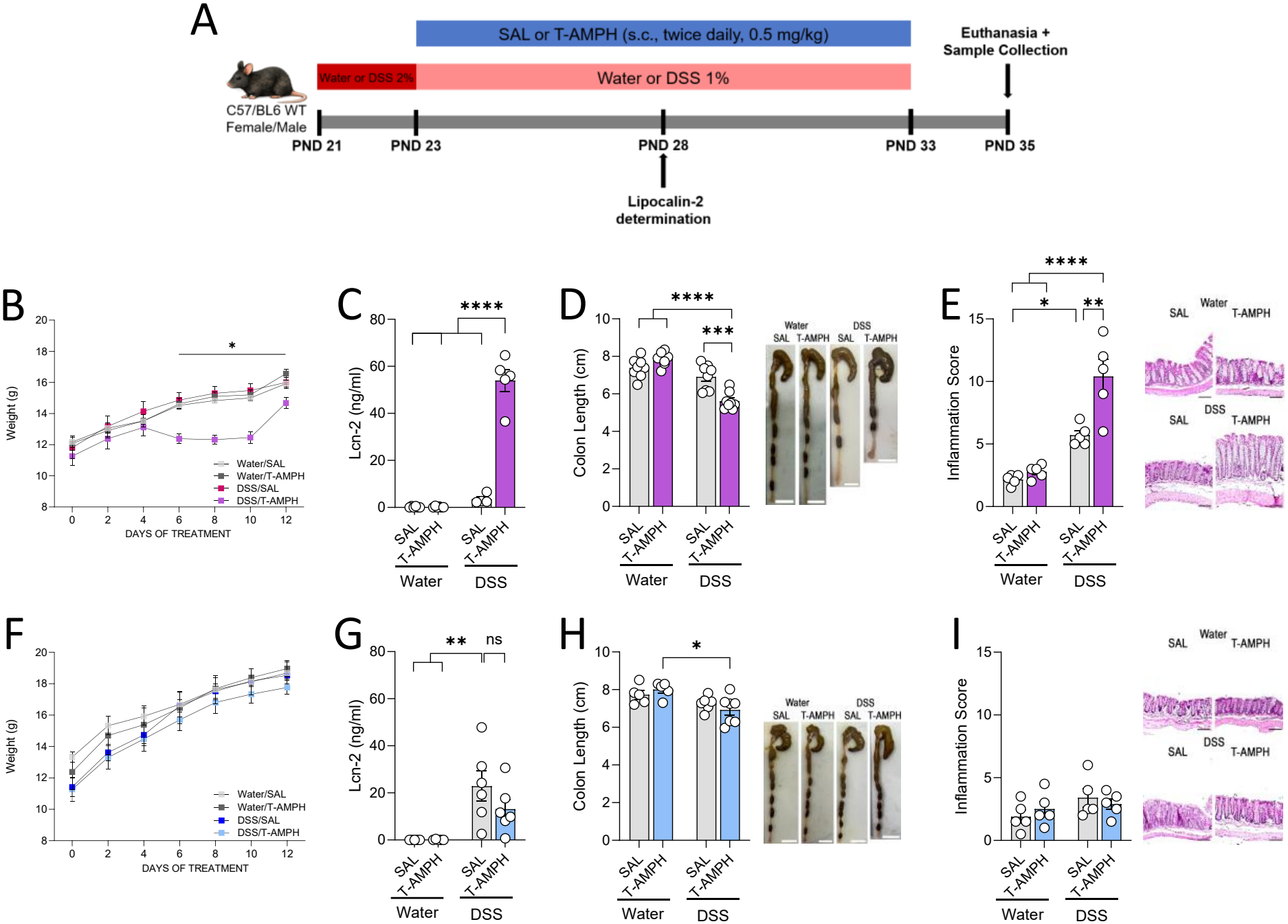
Exposure to Therapeutic-like doses of amphetamine during adolescence exacerbates DSS-induced intestinal pathology in female mice. (A) Experimental timeline for adolescent male and female C57BL/6 mice receiving water or Dextran Sulfate Sodium (DSS) and Saline (SAL) or therapeutic-like dose of amphetamine (T-AMPH). (B) Female body-weight trajectories. (n = 8– 9/group). (C) Female fecal Lipocalin-2 (Lcn-2). (n = 6/group). (D) Female colon length with gross morphology. Scale bars, 1 cm. (n = 8/group). (E) Female histopathology with representative hematoxylin and eosin sections. Scale bar 50 μm. (n = 5/group). (F) Male body-weight trajectories. (n = 5–7/group). (G) Male fecal Lcn-2. (n = 6/group). (H) Male colon length with gross morphology. Scale bars, 1 cm. (n = 5–7/group). (I) Male histopathology with representative H&E sections. Scale bar 50 μm. (n = 5/group). Each dot represents one mouse; data are mean ± SEM from 2 cohorts. \**p* < 0.05; \*\**p* < 0.01; \*\*\*\**p* < 0.0001; ns, not significant. Statistical tests are reported in Materials and Methods section.

### The inflammatory effect of catecholamine-modulating amphetamine exposure is restricted to female adolescence

To determine whether the increased susceptibility to intestinal inflammation observed in females after catecholamine modulation is restricted to adolescence, we performed the same protocol in adult mice (**Figure 2A**). In contrast to the effects observed in adolescence, T-AMPH administration in adult females did not alter body weight trajectories, fecal Lcn-2 levels, colon length, or histopathological profiles compared with DSS-saline animals (**Figure 2B to E**). Together, these results reveal a developmentally restricted susceptibility, in which the exacerbation of intestinal inflammation associated with catecholamine-modulating exposure in females occurs only during adolescence.

**Figure 2.**
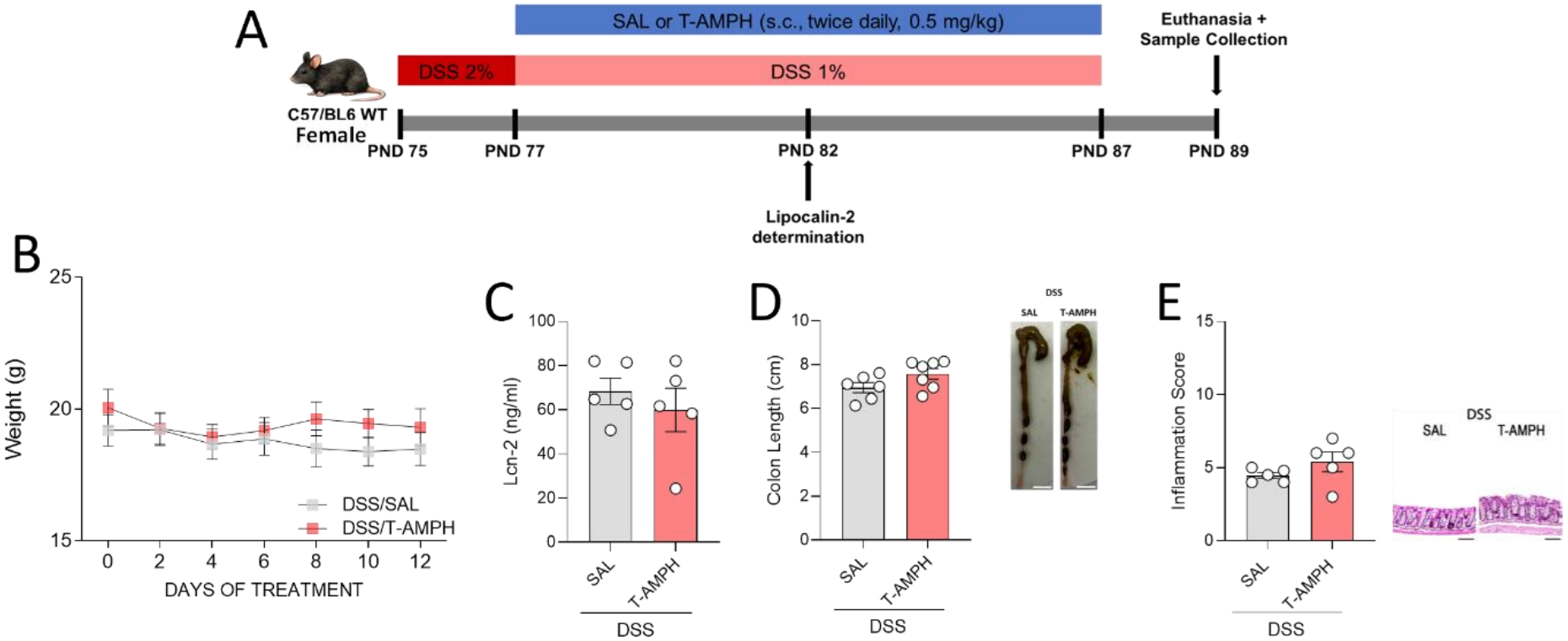
Therapeutic-like doses of amphetamine do not alter DSS-induced intestinal inflammation in adult female mice. **(A)** Experimental timeline for adults female C57BL/6 mice receiving Dextran Sulfate Sodium (DSS) and Saline (SAL) or therapeutic-like dose of amphetamine (T-AMPH). **(B)** Body-weight trajectories. (n = 7/group). **(C)** Fecal Lipocalin (Lcn-2). (n = 5/group). **(D)** Colon length with gross morphology. Scale bars, 1 cm. (n = 6–7/group). **(E)** Histopathology with representative hematoxylin and eosin sections. Scale bars, 50 μm. (n = 4–5/group). Each dot represents one mouse; data are mean ± SEM from 2 cohorts. Statistical tests are reported in Materials and Methods section.

### Norepinephrine signaling is required for amphetamine-induced exacerbation of intestinal inflammation

To test whether increased NE contributes to the intestinal inflammatory susceptibility in T-AMPH–treated adolescent females, a separate cohort of mice was pretreated with Etamicastat, a well-characterized inhibitor of NE synthesis^34^, before T-AMPH administration (**Figure 3A**).

**Figure 3.**
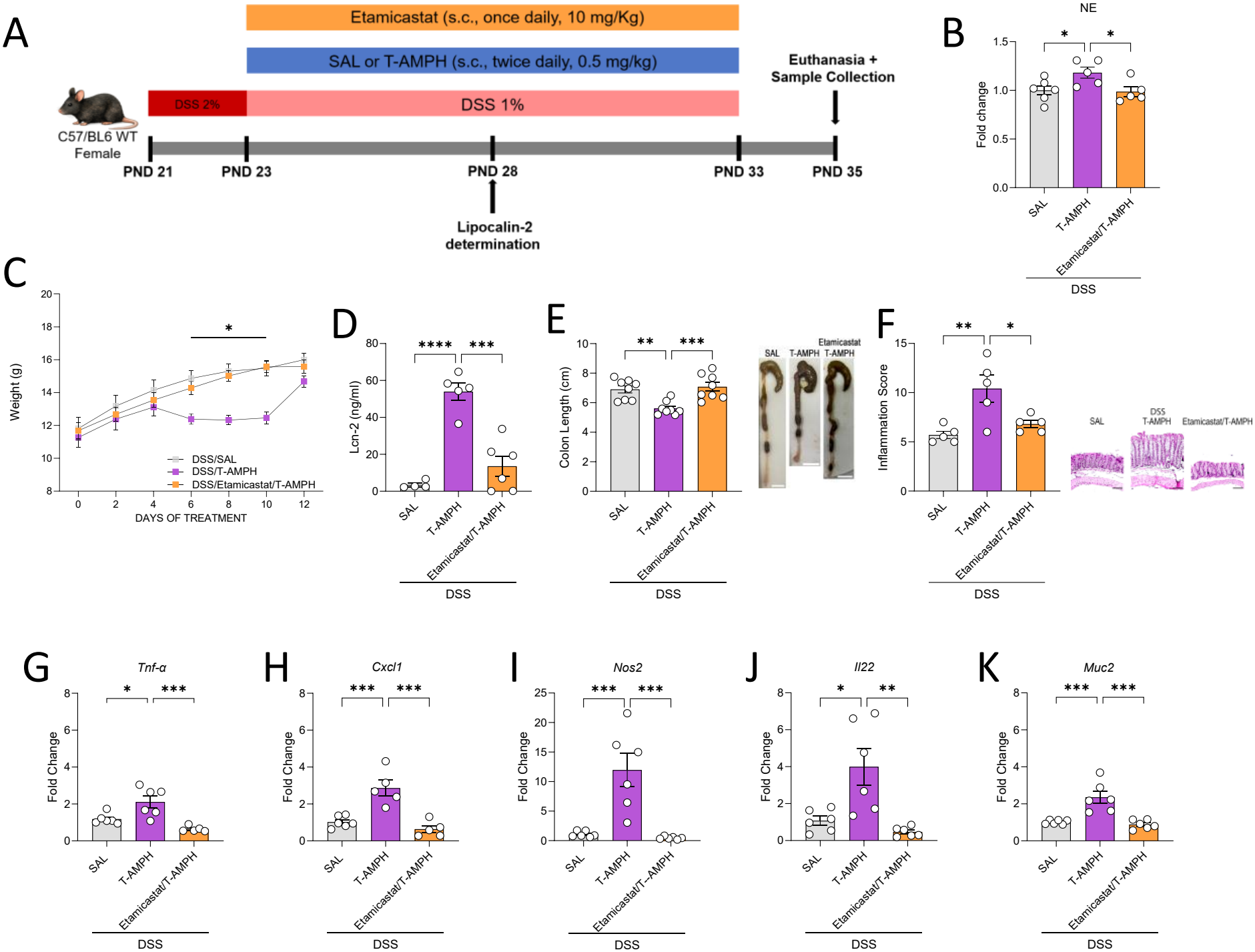
Peripheral norepinephrine synthesis contributes to T-AMPH–associated exacerbation of intestinal inflammation. **(A)** Experimental timeline for adolescent female C57BL/6 mice receiving Dextran Sulfate Sodium (DSS) and Saline (SAL) or therapeutic-like dose of amphetamine (T-AMPH) with or without Etamicastat. **(B)** Plasma norepinephrine (NE) after AMPH at mid-treatment. (n = 5–6/group) **(C)** Body weight trajectories. (n = 8–9/group). **(D)** Fecal Lipocalin-2 (Lcn-2). (n = 4–6/group). **(E)** Colon length with gross morphology. Scale bars, 1 cm. (n = 8/group). **(F)** Histopathology with representative hematoxylin and eosin sections. Scale bars, 50 μm. (n = 5/group). **(G–K)** Colonic *Tnf*, *Cxcl1*, *Nos2*, *Il22*, and *Muc2* expression by qPCR. (n = 5–6/group). Each dot represents one mouse; data are mean ± SEM from 2 cohorts. \**p* < 0.05; \*\**p* < 0.01; \*\*\**p* < 0.001; \*\*\*\**p* < 0.0001. Statistical tests are reported in Materials and Methods section.

Consistent with its known pharmacological action, Etamicastat administration prevented the AMPH-induced increase in plasma NE measured 20 min after psychostimulant administration (**Figure 3B**, one-way ANOVA: F(2,13)= 4.372, p = 0.0353: Fisher’s LSD test DSS/SAL vs DSS/T-AMPH, p = 0.0242; DSS/T-AMPH vs DSS/Etamicastat/T-AMPH, p = 0.0216). We next determined whether suppressing the increase in NE was accompanied by reduced intestinal inflammation. Etamicastat pretreatment reduced the impairment in body-weight gain observed following T-AMPH exposure (**Figure 3C**; two-way ANOVA: Time effect: F_(6,138)_ = 67.89, *p < 0.0001*; Treatment effect: F_(2,23)_ = 4.766, *p = 0.0186*; Time x Treatment interaction: F_(12,138)_ = 5.990, *p < 0.0001*; Bonferroni post hoc *p < 0.05* from day 6 to day 10). Similarly, T-AMPH-induced increases in fecal Lcn-2 were prevented by Etamicastat treatment (**Figure 3D**; one-way ANOVA: F_(2,12)_ = 30.04, *p < 0.0001*; Bonferroni post hoc *p < 0.0001*). At the tissue level, administration of these NE synthesis inhibitor significantly prevented T-AMPH–induced colon shortening (**Figure 3E**; one-way ANOVA: F_(2,21)_ = 10, *p = 0.0005*; Bonferroni post hoc: DSS/SAL vs DSS/T-AMPH, *p = 0.0033*; DSS/Etamicastat/T-AMPH vs DSS/T-AMPH, *p = 0.001*), and increases in histopathology scores (**Figure 3F**; one-way ANOVA: F_(2,12)_ = 8.472, *p = 0.0051*; Bonferroni post hoc: DSS/SAL vs DSS/T-AMPH, *p = 0.0059*; DSS/Etamicastat/T-AMPH vs DSS/T-AMPH, *p = 0.*0323), suggesting an overall reduction in tissue damage. To determine whether these improvements were accompanied by normalization of the colonic inflammatory response at the molecular level, we next measured the expression of selected inflammatory and mucosal-response genes^53, 61^. T-AMPH increased the expression of *Tnf*, *Cxcl1*, *Nos2*, *Il22*, and *Muc2*, whereas etamicastat pretreatment reduced their expression toward levels observed in DSS/SAL controls (**Figure 3G-K**; one-way ANOVA: *Tnf-α* F_(2,14)_ = 12.20, *p = 0.0009*, Bonferroni post hoc: DSS/SAL vs DSS/T-AMPH, *p = 0.0193*, DSS/Etamicastat/T-AMPH vs DSS/T-AMPH, *p = 0.0008*; *Cxcl1* F_(2,13)_ = 19.51, *p = 0.0001*, Bonferroni post hoc: DSS/SAL vs DSS/T-AMPH, *p = 0.0007*, DSS/Etamicastat/T-AMPH vs DSS/T-AMPH, *p = 0.0002*; *Nos2* F_(2,15)_ = 18.33, *p < 0.0002*, Bonferroni post hoc: DSS/SAL vs DSS/T-AMPH, *p = 0.0008*, DSS/Etamicastat/T-AMPH vs DSS/T-AMPH, *p = 0.0005; Il22* F_(2,15)_ = 10.06, *p = 0.0017*, Bonferroni post hoc: DSS/SAL vs DSS/T-AMPH, *p = 0.0102*, DSS/Etamicastat/T-AMPH vs DSS/T-AMPH, *p = 0.0023; Muc2* F_(2,15)_ = 16.31, *p = 0.0002*, Bonferroni post hoc: DSS/SAL vs DSS/T-AMPH, *p = 0.0009*, DSS/Etamicastat/T-AMPH vs DSS/T-AMPH, *p = 0.0003)*. Finally, plasma DA levels were measured after AMPH administration, as this stimulant can also modulate DA availability. No significant differences were observed between groups (**Supplementary Figure 2**). Together, these data identify NE signaling, but not DA signaling, as the functional contributor to heightened inflammatory susceptibility induced by AMPH exposure in adolescent females.

### Increased norepinephrine signaling is associated with coordinated inflammatory transcriptional remodeling in the colon

To define the molecular pathways associated with intestinal inflammatory susceptibility following increased adrenergic signaling, we examined the colonic transcriptional programs. by bulk RNA sequencing (RNA-seq) of whole-colon tissue from adolescent female DSS/SAL and DSS/T-AMPH mice (**Figure 4**). Principal Component Analysis (PCA) revealed a partial separation between DSS/T-AMPH and DSS/SAL samples along the first two components, which together explained 74.8% of the total variance (PC1: 42.1%; PC2: 32.7%). Although PERMANOVA analysis of the global transcriptomic profile revealed a qualitative shift in DSS/T-AMPH samples along PC1, it did not reach statistical significance (**Figure 4A**, R² = 0.20, *p = 0.199*). Based on this segregation, we sought to identify the precise transcriptional signatures responsible for these differences. Using a supervised classification approach (sPLS-DA), we extracted the key genes that contribute most significantly to the distinct separation among the groups. Unlike the PCA, the supervised sPLS-DA model separated DSS/SAL and DSS/T-AMPH samples, with the first component accounting for 93.7% of the variance in the X matrix (**Figure 4B**, repeated 3-fold cross-validation, 100 repeats; BER=0.0225 for the optimal 1-component model), indicating that the identified transcriptional reprogramming is a reproducible biological feature.

**Figure 4.**
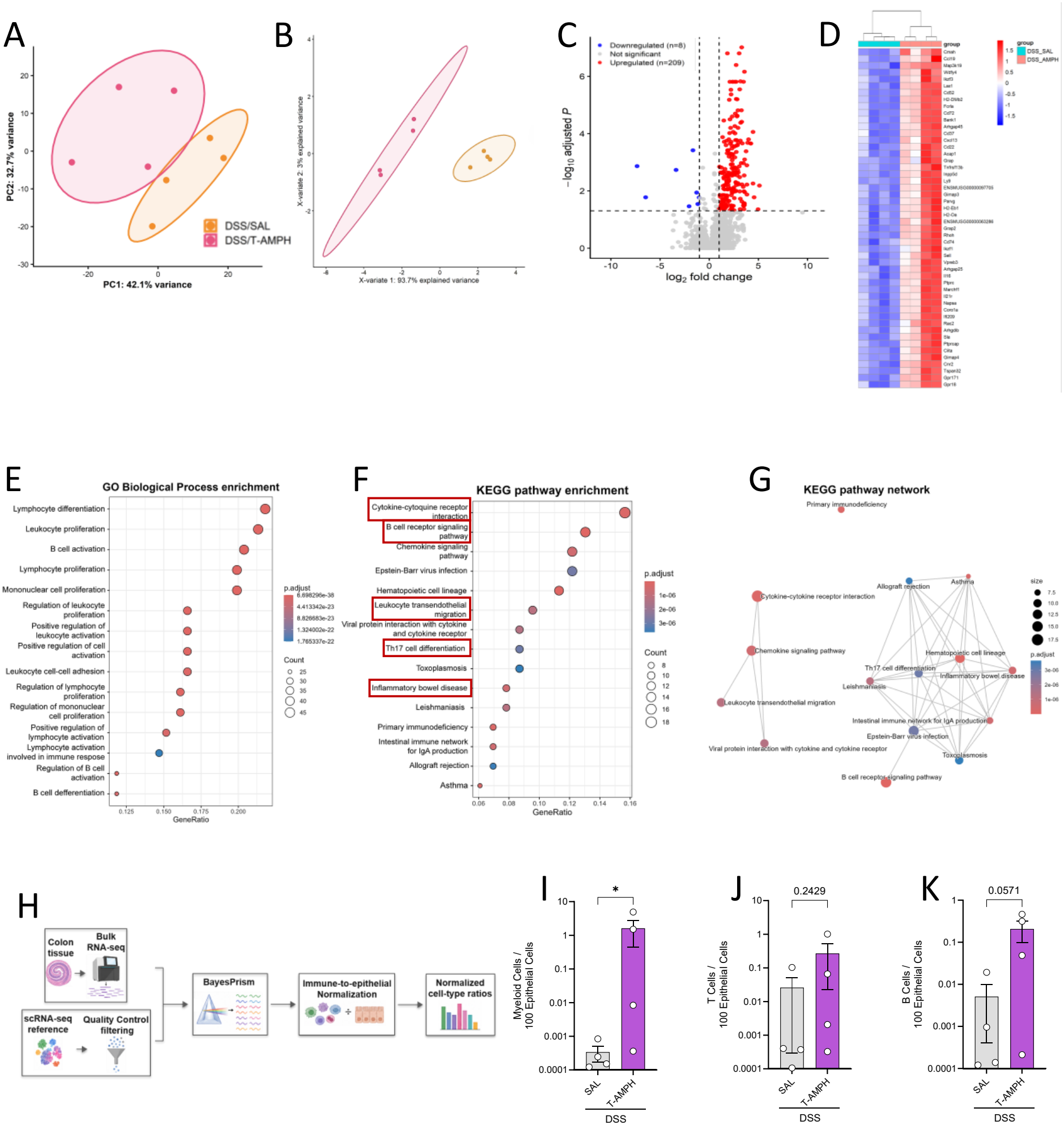
Therapeutic-like doses of amphetamine drive a robust transcriptional and immune response in the colonic mucosa. (**A–D**) Colon bulk RNA-sequencing analyses in adolescent female C57BL/6 mice receiving Dextran Sulfate Sodium (DSS) and Saline (SAL) or therapeutic-like dose of amphetamine (T-AMPH). (n = 4/group): **(A)** Principal component analysis. **(B)** Sparse partial least-squares discriminant analysis. **(C)** Volcano plot. **(D)** Heatmap of the top 50 differentially expressed genes. Red and blue denote 209 upregulated and 8 downregulated genes, respectively (FDR<.05; |log₂ fold change|>1). **(E)** Gene Ontology. **(F)** KEGG enrichment. **(G)** KEGG network analyses of upregulated genes. **(H)** BayesPrism workflow. **(I–K)** Myeloid-, T-cell-, and B-cell-to-epithelial ratios (n = 4/group). Each dot represents one mouse; data are mean ± SEM from 2 cohorts. \**p* < 0.05. Statistical tests are reported in Materials and Methods section.

To identify critical genes involved in this transcriptional reprogramming, we performed a differential expression analysis. We observed a predominance of upregulated gene expression in the DSS/T-AMPH animals (**Figure 4C**). Specifically, 209 transcripts were significantly up-regulated compared to only 8 down-regulated genes (FDR < 0.05 and |log_2_ Fold Change| > 1), indicating a widespread shift in the colonic transcriptome. Hierarchical clustering of the top 50 differentially expressed genes confirmed robust, group-specific transcriptional signatures, demonstrating a highly consistent shift induced by increased adrenergic signaling in the expression of neuroimmune and chemotactic mediators, including cannabinoid receptor 2 (*Cnr2)*, C-X-C motif chemokine ligand 13 (*Cxcl13)*, L-Selectin (*Sell)*, and the antigen-presentation regulator class II major histocompatibility complex transactivator (*Ciita*)^62, 63^ (**Figure 4D**).

### Increased adrenergic signaling is associated with inflammatory pathway activation and mucosal immune infiltration

To define the biological processes associated with adrenergic signaling–enhanced intestinal inflammation, we performed global colonic transcriptomic profiles. Gene Ontology (GO) biological process enrichment analysis showed strong over-representation of terms related to lymphocyte differentiation, leukocyte proliferation, immune cell activation, and regulation of inflammatory responses in female mice exposed to T-AMPH (**Figure 4E**). Furthermore, a Kyoto Encyclopedia of Genes and Genomes (KEGG) pathway enrichment analysis identified significant enrichment of immune regulatory pathways, including cytokine–cytokine receptor interaction, chemokine signaling, B-cell receptor signaling, Th17 differentiation, and IBD–associated pathways (**Figure 4F**). Crucially, network visualization revealed that these pathways are highly interconnected (**Figure 4G**), with chemokine signaling linking to leukocyte migration, as well as to core IBD and Th17 pathways supporting a coordinated inflammatory transcriptional program associated with increased adrenergic signaling in the colonic mucosa.

Since NE is a critical modulator of specific immune cell populations^64^, we next performed a computational deconvolution analysis^65^ (**Figure 4H**) to evaluate potential alterations in the mucosal immune architecture. Using the high-resolution single-cell RNA sequencing (scRNA-seq) reference atlas of the mouse colon (GEO Accession: GSE264408), we found that DSS/T-AMPH mice exhibited a significant increase in the myeloid-to-epithelial cell ratio compared to DSS/SAL controls (**Figure 4I**; Mann-Whitney, *p < 0.05*). Furthermore, we observed a trend toward an increased B cell-to-epithelial ratio (**Figure 4J**; Mann-Whitney, *p = 0.0571*), while T cell-to-epithelial ratio remained unaltered (**Figure 4K**; Mann-Whitney, *p = 0.2429*), which tightly aligns with our GO pathway enrichment findings. Collectively, these findings link increased adrenergic signaling to coordinated inflammatory transcriptional remodeling and myeloid enrichment in the colonic mucosa of adolescent females.

### ADRA2A adrenergic receptor signaling mediates NE-induced susceptibility to intestinal inflammation

To identify the downstream signaling through which NE elevation exacerbates inflammation, we next focused on the contribution of adrenergic receptors. Following release, NE engages adrenergic receptors expressed by immune and epithelial cells, with different subtypes exerting distinct effects on inflammatory responses^26^. α-adrenergic signaling, and specifically activation of the α_2A_-adrenergic receptor (ADRA2A), has been implicated in the amplification of mucosal immune activation and epithelial barrier dysfunction in experimental models of intestinal inflammation^25^. Therefore, to test whether this receptor signaling mediates the pathological effects of NE, DSS/T-AMPH adolescent female mice were pre-treated with BRL44408, a selective ADRA2A antagonist^35^ (**Figure 5A**). We found that while BRL44408 pretreatment did not restore the reduced weight gain associated with T-AMPH exposure (**Figure 5B**), it markedly attenuated intestinal inflammatory pathology. Specifically, α_2A_ receptor blockade significantly prevented the increases in fecal Lcn-2 levels (**Figure 5C**; one-way ANOVA: F_(2,11)_ = 49.63, *p < 0.0001*; Bonferroni post hoc *p < 0.*0001), the reduction in colon length (**Figure 5D**; one-way ANOVA: F_(2,19)_ = 13.33, *p = 0.0002*; Bonferroni post hoc: DSS/SAL vs DSS/T-AMPH, *p = 0.0008*; DSS/BRL44408/T-AMPH vs DSS/T-AMPH, *p = 0.*0008), and the increase in histopathological damage observed after T-AMPH treatment (**Figure 5E**; one-way ANOVA: F_(2,12)_ = 8.516, *p = 0.005*; Bonferroni post hoc: DSS/SAL vs DSS/T-AMPH, *p = 0.*0107; DSS/BRL44408/T-AMPH vs DSS/T-AMPH, *p = 0.0123*). At the molecular level, α_2A_ receptor blockade attenuate NE–induced alterations in pro-inflammatory cytokines genes expression and genes associated with mucosal barrier function (**Figure 5F-J**; one-way ANOVA: *Tnf-α* F_(2,14)_ = 16.30, *p = 0.0002*; Bonferroni post hoc: DSS/SAL vs DSS/T-AMPH, *p = 0.0188*; DSS/BRL44408/T-AMPH vs DSS/T-AMPH, *p = 0.0002; Cxcl1* F_(2,13)_ = 23.48, *p < 0.0001*; Bonferroni post hoc: DSS/SAL vs DSS/T-AMPH, *p < 0.0004*; DSS/BRL44408/T-AMPH vs DSS/T-AMPH, *p < 0.0001; Nos2* F_(2,16)_ = 17.39, *p < 0.0001*; Bonferroni post hoc: DSS/SAL vs DSS/T-AMPH, *p < 0.0005*; DSS/BRL44408/T-AMPH vs DSS/T-AMPH, *p < 0.0002; Il22* F_(2,15)_ = 10.39, *p = 0.0015*; Bonferroni post hoc: DSS/SAL vs DSS/T-AMPH, *p = 0.0100*; DSS/BRL44408/T-AMPH vs DSS/T-AMPH, *p = 0.0019; Muc2* F_(2,15)_ = 16.28, *p = 0.0002*; Bonferroni post hoc: DSS/SAL vs DSS/T-AMPH, *p = 0.0006*; DSS/BRL44408/T-AMPH vs DSS/T-AMPH, *p = 0.0004*). These findings identify adrenergic signaling via ADRA2A as a critical downstream effector linking elevated NE levels to exacerbated intestinal inflammation in females during adolescence.

**Figure 5.**
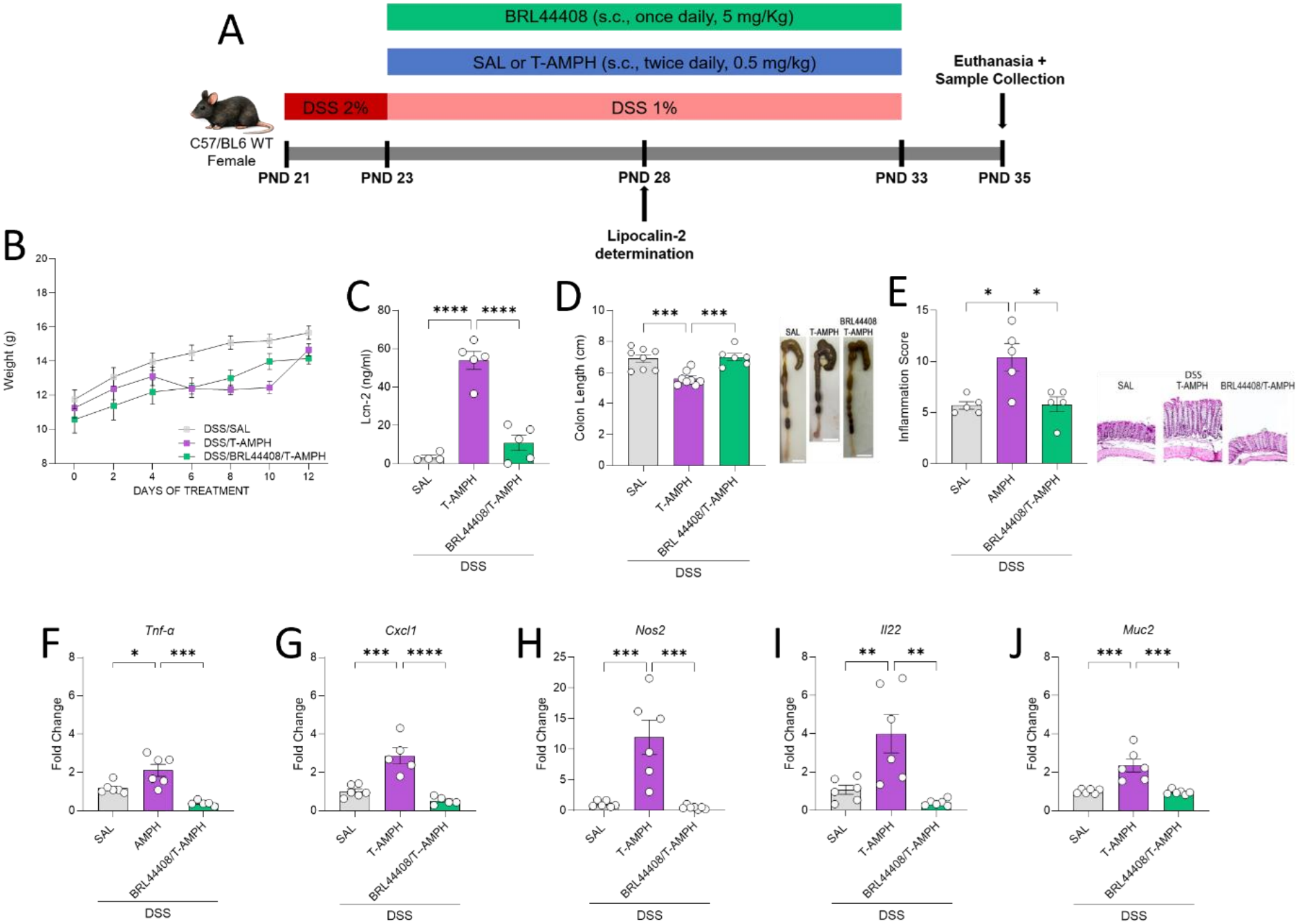
ADRA2A antagonism attenuates T-AMPH–associated intestinal inflammation in adolescent female mice. **(A)** Experimental timeline for adolescent female C57BL/6 mice receiving Dextran Sulfate Sodium (DSS) and Saline (SAL) or therapeutic-like dose of amphetamine (T-AMPH) with or without BRL44408. **(B)** Body weight trajectories. (n = 6–8/group). **(C)** Fecal Lipocalin-2 (Lcn-2). (n = 4–5/group). **(D)** Colon length with gross morphology. Scale bars, 1 cm. (n = 8/group). **(E)** Histopathology with representative hematoxylin and eosin sections. Scale bars, 50 μm. (n = 5/group). **(F–J)** Colonic *Tnf*, *Cxcl1*, *Nos2*, *Il22*, and *Muc2* expression by qPCR. (n = 5–6/group). Each dot represents one mouse; data are mean ± SEM from 2 cohorts. \**p* < 0.05; \*\**p* < 0.01; \*\*\**p* < 0.001; \*\*\*\**p* < 0.0001. Statistical tests are reported in Materials and Methods section. ADRA2A, α2A-adrenergic receptor.

### Developmental changes in colonic adrenergic receptor expression are age– and sex-dependent

Given the functional role of ADRA2A signaling in the inflammatory response and the age– and sex-dependent susceptibility observed in our model, we next examined whether developmental changes in colonic adrenergic receptor expression might contribute to these susceptibility differences. To this end, we performed developmental profiling of colonic adrenergic receptor expression in male and female mice across key developmental stages: early adolescence (PND 21), mid-adolescence (PND 35), and adulthood (PND 75)^66^, allowing us to assess both between-sex differences and developmental changes within each sex (**Figure 6A**). To allow for direct comparison of developmental trajectories between sexes, we normalized the expression values to the PND 21 female baseline. We found that adolescent females exhibited a robust, transient peak in colonic *Adra2a* expression at PND 35, significantly surpassing age-matched males (**Figure 6B**; two-way ANOVA: main effect of time F_(2,22)_ = 8.174, *p = 0.0022*; main effect of sex F_(1,22)_ = 11.98, *p = 0.0022*; time x sex interaction F_(2,22)_ = 9.472, *p = 0.0011*; Bonferroni post hoc: FEMALE vs MALE, *p < 0.0001*). Notably, by adulthood (PND 75), this sex-specific difference resolved, with female *Adra2a* expression decreasing levels comparable to those observed in males. To further characterize these developmental patterns, we next examined changes in receptor expression within each sex. In females, *Adra2a* expression increased significantly from PND21 to PND35 and subsequently decreased from PND35 to PND75 (**Figure 6B**, Bonferroni post hoc: Female PND21 vs PND35, *p* < 0.0001: PNDS35 vs PND75, *p* < 0.0003), whereas no significant age-dependent changes were detected in males. Furthermore, since NE also binds to β-adrenergic receptors (*Adrb1* and *Adrb2*), which typically exert anti-inflammatory effects in the gut mucosa^67^ and modulate the net immunomodulatory outcome of NE^68^, we next measured their levels during the same developmental ages. We observed that at PND 21, males exhibited higher *Adrb1* expression than age matched females (**Figure 6C**; two-way ANOVA: main effect of time F_(2,19)_ = 0.7252, *p = 0.4972*; main effect of sex F_(1,19)_ = 1.169, *p = 0.2932*; time x sex interaction F_(2,19)_ = 3.594, *p = 0.0475*; Bonferroni post hoc: FEMALE vs MALE, *p = 0.0357*) and an upward trend in *Adrb2* (**Figure 6D**; *p = 0.06*) compared to age-matched females. No significant developmental changes in either *Adrb1* or *Adrb2* were detected within males or females.

**Figure 6.**
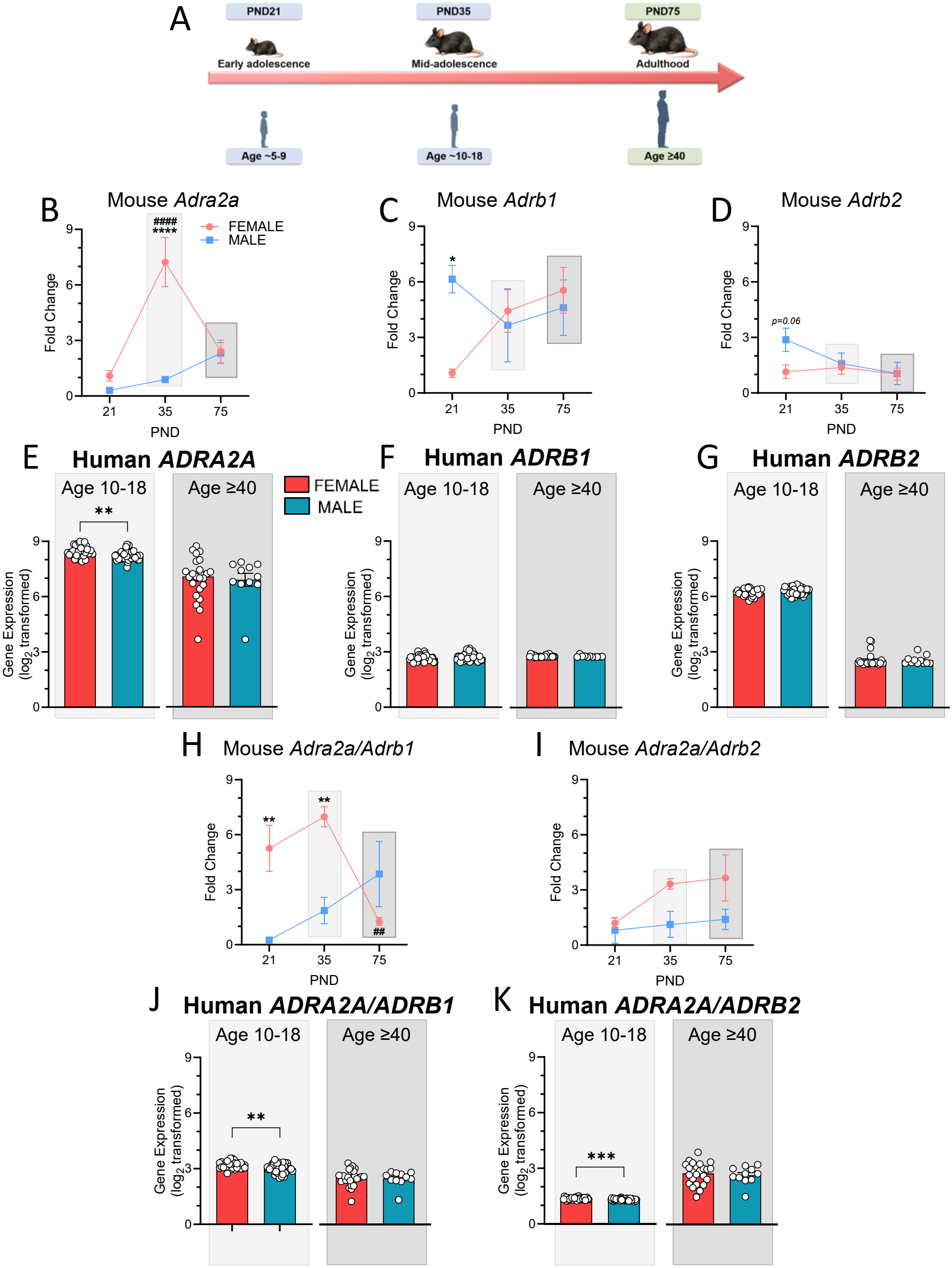
Cross-species adrenergic receptor profiles reveal an adolescent female-biased expression pattern in the colon. (A) Comparative mouse–human developmental timeline. (B–D) Colonic *Adra2a*, *Adrb1*, and *Adrb2* expression in naïve female and male mice at postnatal day (PND) 21, PND35, and PND75 (n = 3–6/sex/time point). **(E–G)** Colonic *ADRA2A*, *ADRB1*, and *ADRB2* expression in human datasets from adolescents aged 10–18 years (31 females, 47 males) and adults aged ≥40 years (24 females, 11 males). **(H–I)** Mouse *Adra2a/Adrb1* and *Adra2a/Adrb2* expression ratios. **(J–K)** Corresponding human ratios. Gray shading denotes adulthood. Each symbol represents one mouse or human sample; data are mean ± SEM. \**p* < 0.05; \*\**p* < 0.01; \*\*\**p* < 0.001; \*\*\*\**p* < 0.0001 compared to male, same age; ^##^*p* < 0.01; ^####^*p* < 0.0001 compared to same sex, different age. Statistical tests are reported in Materials and Methods section.

To examine the relative balance between α2A– and β-adrenergic receptor expression across development, we next calculated *Adra2a/Adrb1* and *Adra2a/Adrb2* expression ratios. We found a striking sex-specific in the *Adra2a*/*Adrb1* ratio during early life, with females displaying a higher ratio compared to age-matched males with a peak in PND 35, that dopped at PND75 (**Figure 6H**; two-way ANOVA: main effect of time F_(2,17)_ = 2.773, *p = 0.0907*; main effect of sex F_(1,17)_ = 12.00, *p = 0.003*; time x sex interaction F_(2,17)_ = 12.56, *p = 0.0004*; Bonferroni post hoc: FEMALE vs MALE, PND21: *p = 0.004*, PND35: *p = 0.0017*). Within females, the *Adra2a/Adrb1* ratio was significantly higher at both PND21 and PND35 than at PND75 (**Figure 6H**, Bonferroni post hoc: Female PND21 vs PND75, *p* < 0.0084: PND35 vs PND75, *p* < 0.003), whereas no developmental differences were detected in males. In contrast, the *Adra2a*/*Adrb2* ratio showed an overall sex effect (**Figure 6I**; two-way ANOVA: main effect of sex F_(1,16)_=6.667, *p=0.020*), but no individual age-specific comparison or within sex developmental comparison reached statistical significance. These findings support a developmental window of vulnerability in females, marked by transiently increased *Adra2a* and *Adra2a/Adrb1* expression during adolescence, which may predispose females to inflammatory responses triggered by increased NE availability.

### Analysis of human colonic transcriptomic data reveals concordant age– and sex-dependent adrenergic receptor expression patterns

To assess whether a similar developmental expression pattern is present in humans, we analyzed publicly available human colonic mucosal transcriptomic datasets stratified by youth (Age 10–18) (GEO Accession: GSE126124)^55^ and adult (Age ≥40) (GEO Accession: GSE38713)^56^. Strikingly, this precise developmental pattern was recapitulated in human colonic tissue. Young human females (Age 10–18) displayed a significant elevation in colonic *ADRA2A* expression compared to age-matched males (**Figure 6E**; *t*-test: *t_(3)_ = 76, p = 0.0019*), a sexually dimorphic profile that completely resolved in adulthood (Age ≥40) (**Figure 6E**). In contrast, *ADRB1* and *ADRB2* expression did not differ significantly between sexes in the 10–18-year cohort (**Figure F–G**), consistent with the similar expression observed between female and male mice at PND35 (**Figure 6C–D**). In both species, these receptor profiles remain stable and comparable between sexes in adulthood (**Figure 6F-G).** Finally, analysis of human transcriptional ratios revealed a remarkable overlap with our mouse data, showing significantly elevated *ADRA2A*/*ADRB1* (**Figure 6J**; *t*-test: *t_(3)_ = 76, p = 0.0081*) and *ADRA2A*/*ADRB2* (**Figure 6K**; *t*-test: *t_(3)_ = 76, p = 0.0005*) ratios in young females, compared to males. As in mice, this biochemical divergence was strictly age-dependent, with the ratio between sexes completely converging in the adult human samples (**Figure 6J-K**). Together, these cross-species analyses reveal concordant age– and sex-dependent patterns of colonic adrenergic receptor expression, characterized by female-biased *ADRA2A* expression and higher relative *ADRA2A*-to-β-adrenergic receptor expression during adolescence, both of which are absent in adulthood.

## DISCUSSION

Here, we show that increased adrenergic signaling can selectively exacerbate colonic inflammation in female mice during adolescence. This phenotype is associated with increased NE levels, while inhibition of NE synthesis and pharmacological blockade of ADRA2A attenuated intestinal pathology, supporting a functional role for the NE-ADRA2A axis. Our data further revealed that the adolescent female gut is characterized by a transient, developmentally regulated increase in *Adra2a* expression, a profile not observed in age-matched males. Consistent with our mouse findings, analysis of human colonic transcriptomic datasets revealed concordant sex– and age-dependent patterns of adrenergic receptor expression. By linking catecholaminergic signaling to developmental and sex-dependent inflammatory susceptibility, our findings provide a new conceptual framework for understanding how neuroimmune pathways shape vulnerability to intestinal inflammation.

Our findings indicate that enhanced noradrenergic signaling influences mucosal inflammation in a sex– and developmental-stage-dependent manner, with adolescent females, but not age-matched males, exhibiting exacerbated DSS-induced colitis. This window of vulnerability may reflect the substantial structural, neuroendocrine, and immune remodeling that occurs in the gastrointestinal tract during adolescence^15^. During puberty, sex hormones contribute to the divergence of neuroimmune regulation between females and males^11, 12^ and to ongoing reorganization of the enteric nervous system and mucosal immune networks^13, 14^. In females, ovarian hormones are important regulators of both immune function and adrenergic receptor expression across multiple cell types^69–71^. These effects suggest that pubertal hormonal signaling might contribute to the heightened sensitivity to noradrenergic stimulation observed in adolescent females.

We found that increases in NE were associated with broad transcriptional remodeling of the adolescent female colonic mucosa. This reorganization is accompanied by a significant enrichment of pathways involved in leukocyte recruitment, Th17 signaling, and B-cell– and IgA-associated responses. Strikingly, this molecular profile shares key features of the transcriptomic signature of IBD, in which mucosal immune homeostasis is frequently compromised^72^. Consistent with this pattern, our deconvolution analysis revealed a cellular rearrangement, with an increase in the myeloid-to-epithelial cell ratio, which is consistent with clinical evidence showing expansion and altered activation of mucosal myeloid populations in IBD^73, 74^. These findings implicate the myeloid compartment as a potential contributor to the amplified inflammatory response associated with increased NE signaling observed in adolescent female mice. Given that catecholamines can actively modulate the immune microenvironment by altering the metabolic and activation states of lymphocytes and myeloid cells^64^, increased adrenergic tone may serve as a neuroimmune trigger that shifts the adolescent female mucosa toward a more activated, pro-inflammatory environment.

At the molecular level, we identified ADRA2A as a functional downstream contributor to NE–associated intestinal pathology. Among the various adrenergic subtypes, the relative balance between α– and β-adrenergic signaling can shape the mucosal immune response. Although α_2A_-AR signaling has been implicated in amplifying inflammatory responses^75^, β-AR activation often promotes anti-inflammatory or regulatory responses^76^. In line with our findings, preclinical models indicate that α_2A_-ARs activation exacerbates colitis by increasing pro-inflammatory cytokine production and disrupting epithelial barrier integrity^24, 25, 35^. Since ADRA2A is highly expressed in gut-resident cells^77^, sustained activation by NE may alter epithelial or immune-cell function in ways that promote mucosal inflammation^64^.

Adolescent neuroimmune divergence^11, 12^ can shape intestinal responses to systemic perturbations differently from the responses observed in adulthood^78^. In line with this evidence, we found that the heightened susceptibility observed in adolescent females is absent in adulthood, supporting adolescence as a distinct window of vulnerability to adrenergic inflammatory signaling. Our molecular and cellular analyses are consistent with this transient, female-biased susceptibility. Specifically, increased colonic *Adra2a* expression and a higher *Adra2a-to-Adrb1* mRNA ratio were observed in adolescent females, an expression profile that may enhance responsiveness to increased NE. This adrenergic profile may also contribute to the differences observed between males and females during adolescence. We found that adolescent female mice exhibit higher *Adra2a* expression and a pronounced pro-inflammatory shift in the *Adra2a/Adrb1* and *Adra2a/Adrb2* ratios compared to age-matched males, whereas these sex differences are not detected in adults. Importantly, analysis of human colonic transcriptomic datasets revealed a concordant pattern, with young females exhibiting higher *ADRA2A* expression and *ADRA2A/ADRB1* and *ADRA2A/ADRB2* transcript ratios than age-matched males, but no comparable sex differences in adulthood. This developmental pattern is consistent with previous evidence showing that stress-induced increases in NE in adults do not significantly alter intestinal pathology^79^. Nevertheless, adrenergic signaling may influence disease under other experimental conditions. For example, β-adrenergic signaling has been shown to contribute to colitis exacerbation in adult male mice under social stress^80^. Together, these observations suggest that adrenergic susceptibility may emerge at different developmental stages or under distinct environmental conditions in males and females.

By bridging the gap between neuroimmunology and gastroenterology, our study identifies increased NE-driven adrenergic signaling as a developmental– and sex-dependent modifier of susceptibility to intestinal inflammation. The developmental adrenergic profile identified in our mouse model was also reflected in human colonic transcriptomic datasets, which revealed similar age– and sex-associated differences in adrenergic receptor expression. This cross-species concordance suggests that such developmental variation may contribute to clinically observed differences in inflammatory gastrointestinal disease^4, 5^. Together, our findings support the NE– ADRA2A axis as a mechanism linking increased adrenergic activity to exacerbated mucosal inflammation during a defined window of susceptibility. The identification of ADRA2A as a pharmacologically tractable neuroimmune mediator supports further evaluation of the peripheral adrenergic axis as a potential target for limiting inflammatory exacerbation. More broadly, these findings establish a mechanistic framework in which developmental stage, biological sex, and neuroimmune signaling converge to shape susceptibility to intestinal inflammation.

### Limitations of the study

Some limitations should be considered. First, AMPH was selected as a controlled pharmacological strategy to increase catecholaminergic tone and isolate the contribution of enhanced adrenergic signaling from the broader physiological response to sympathetic activation. Although we did not detect alterations in dopamine levels, we acknowledge that AMPH may not fully recapitulate the spatial, temporal, or tissue-specific patterns of NE release associated with physiological sympathetic activation. Second, developmental adrenergic receptor expression was measured in bulk colonic tissue, preventing identification of the epithelial, immune, neural, or stromal populations responsible for the observed expression patterns. Third, transcript-level ADRA2A/ADRB ratios do not directly reflect receptor protein abundance or functional signaling balance. Finally, although our findings implicate pubertal development, the contribution of ovarian hormones to the female-specific phenotype was not directly tested. Cell-specific receptor deletion, hormonal manipulation, and physiological models of sympathetic activation will be required to address these limitations and define the underlying mechanisms.

## Data Availability

All the data that supports the findings of this study are available at **DOI: 10.5281/zenodo.21283843** and from the corresponding author, S.C., upon reasonable request.

## Acknowledgements

We thank Susana Delgado Ocana and Kaitlin Castell for carefully reviewing the manuscript and providing valuable feedback

## Declaration of interests

The authors declare no competing interests.

## Author Contributions

G.H. and S.C. conceived and designed the experiments. G.H. and Z.C. performed the experiments. G.H., Z.C., and S.C. analyzed the results. G.H. and S.C. wrote the paper with input from all the authors.

## Funding

Research reported in this publication was supported by the Duncan and Nancy MacMillan Faculty Development Chair Endowment Fund and the Scialog grant #SA-MND-2023-038b from Research Corporation for Science Advancement and the Frederick Gardner Cottrell Foundation to Dr. Cuesta. Additionally, this research was supported by an NIH Director’s New Innovator Award (1DP2AT013279-01) to Dr. Cuesta. The content is solely the responsibility of the authors and does not necessarily represent the official views of the National Institutes of Health.

## Notes

### Competing Interest Statement

The authors have declared no competing interest.

