## Supplementary material for "Developmental regulation of the NE-ADRA2A axis shapes sex-specific susceptibility to intestinal inflammation": Suplementary Files

*Correspondence should be addressed to Dr. Santiago Cuesta (santiago.cuesta@rutgers.edu)

**Supplementary Table 1**

Primers used in Real-Time PCR analysis

| Gene | Forward (5' to 3') | Reverse (5' to 3') |
| --- | --- | --- |
| ***GAPDH*** | AGGTCGGTGTGAACGGATTTG | TGTAGACCATGTAGTTGAGGTCA |
| ***Tnf-α*** | CCCTCACACTCAGATCATCTTCT | GCTACGACGTGGGCTACAG |
| ***Cxcl1*** | CTGGGATTCACCTCAAGAACATC | CAGGGTCAAGGCAAGCCTC |
| ***Nos2*** | GTTCTCAGCCCAACAATACAAGA | GTGGACGGGTCGATGTCAC |
| ***Il22*** | ATGAGTTTTTCCCTTATGGGGAC | GCTGGAAGTTGGACACCTCAA |
| ***Muc2*** | TGAAGACCGAGATTGTGCCC | AGATGACGTTGAGCTGGGTG |
| ***Adra2a*** | GTGACACTGACGCTGGTTTG | CCAGTAACCCATAACCTCGTTG |
| ***Adrb1*** | CTCATCGTGGTGGGTAACGTG | ACACACAGCACATCTACCGAA |
| ***Adrb2*** | GGGAACGACAGCGACTTCTT | GCCAGGACGATAACCGACAT |

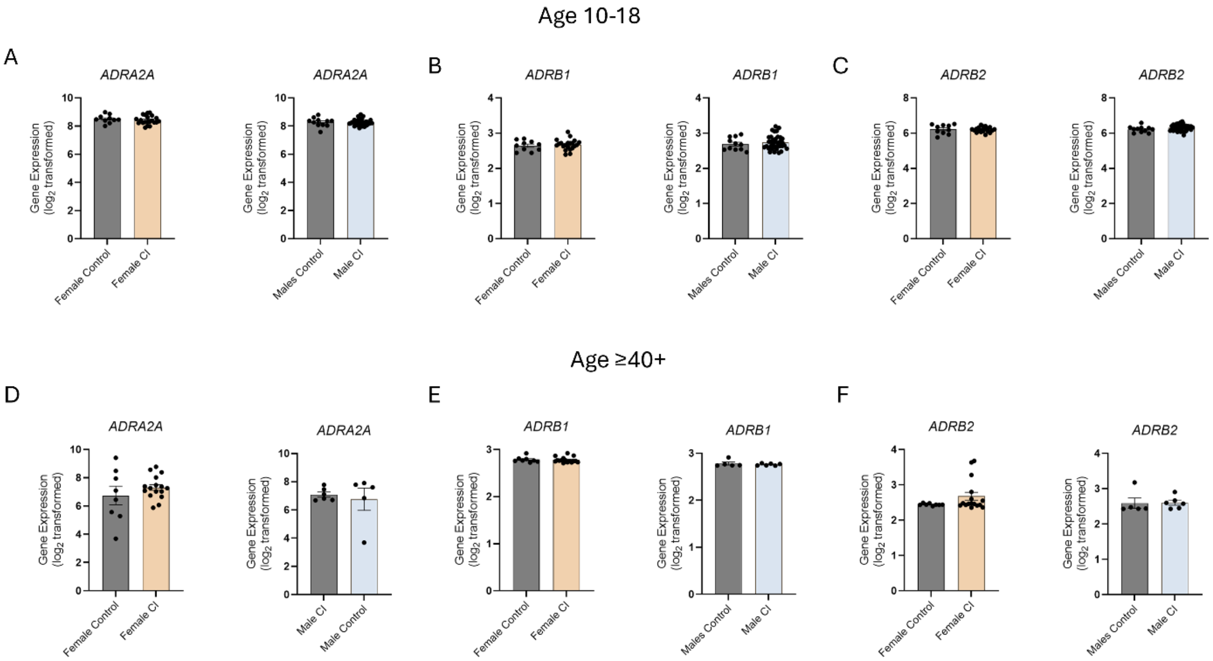


**Supplementary Figure 1. Colonic adrenergic receptor expression remains stable across healthy control and colonic inflammatory (CI) states in human cohorts**. Adrenergic receptor expression profiles stratified by sex and clinical condition in human mucosal datasets. **(A–C)** Youth cohort (Ages 10–18 years; female: n = 10 control, n = 21 inflammatory states; male: n = 11 control, n = 36 inflammatory state) showing $log_2$-transformed expression levels for **(A)** ADRA2A, **(B)** ADRB1, and **(C)** ADRB2. **(D–F)** Adult cohort (Ages ≥40 years; female: n = 8 control, n = 16 inflammatory state; male: n = 5 control, n = 6 inflammatory state) showing corresponding expression levels for **(D)** ADRA2A, **(E)** ADRB1, and **(F)** ADRB2. Each symbol represents an individual human sample; data are presented as mean ± SEM. Statistical analyses revealed no significant differences between healthy control and colonic inflammatory groups within either sex.

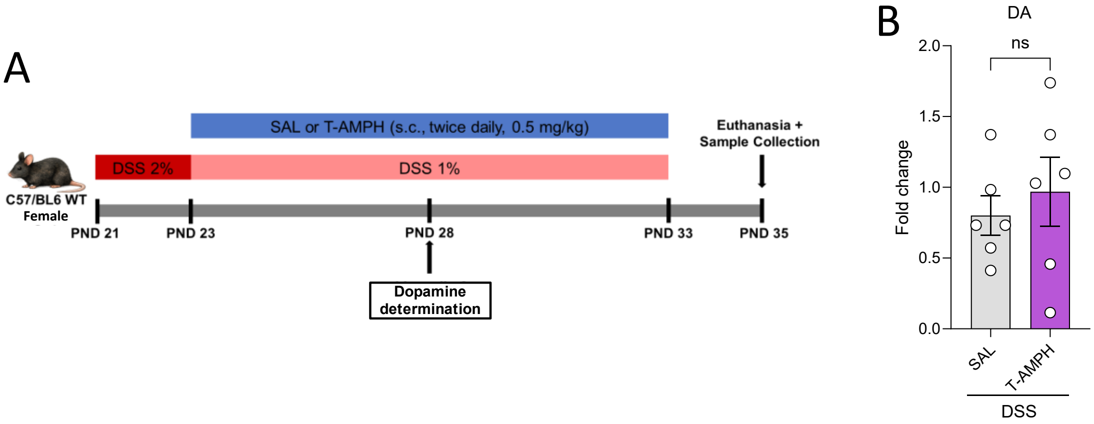


**Supplementary Figure 2. Amphetamine treatment does not increase peripheral dopamine levels. (A)** Experimental timeline for adolescent female C57BL/6 mice receiving Dextran Sulfate Sodium (DSS) and Saline (SAL) or therapeutic-like dose of amphetamine (T-AMPH). **(B)** Plasma dopamine (DA) after AMPH at mid-treatment. (n = 6/group). Each dot represents one mouse; data are mean ± SEM from 2 cohorts.
